# Subject-Independent and External Validation of Reinforcement Learning-Based Adaptive Filter Selection for PPG Heart-Rate Estimation

**DOI:** 10.64898/2026.12.14.773050

**Authors:** Md Ahadul Haque Suvo, Mubin Azam, Mohammad Samiul Islam

**Affiliations:** Aviation and Aerospace University Bangladesh

## Abstract

This manuscript studies adaptive PPG preprocessing as a subject-independent generalization problem. Six interpretable signal-processing operations are evaluated with a common peak-based estimator, and all learned quantities are fitted only within subject-grouped training folds. The controller receives only quality, entropy, peak-regularity, estimate-history, and action-history descriptors that are available at deployment. Across 53 BIDMC subjects, Q-learning obtained 3.840 plus-or-minus 8.965 BPM MAE, while fixed 0.7–4 Hz Butterworth filtering obtained 3.819 plus-or-minus 8.956 BPM; no paired Q-learning comparison survived Holm correction. An independent public-dataset replication on SensSmartTech (338 recordings from 32 volunteers) was concordant: fixed Butterworth filtering reached 3.221 BPM MAE and Q-learning reached 3.744 BPM. Since acquisition protocols differ, external results are reported descriptively rather than pooled. The contribution is a reproducible, leakage-controlled benchmark that identifies the limits of tabular adaptation as explicitly as its potential benefits.

## 1 Introduction

PPG is attractive for continuous cardiovascular monitoring because it is inexpensive and compatible with wearable devices. Its practical limitation is not merely noise amplitude: contact force, perfusion, motion, waveform morphology, and sensor placement alter the signal in subject-specific ways. A preprocessing choice that appears useful for one recording can therefore be unhelpful for another.

This paper asks a deliberately constrained engineering question: when complete individuals are held out, can a controller choose among a small set of interpretable preprocessing operations more reliably than a carefully tuned fixed operation? This differs from predicting heart rate directly with a high-capacity model. The peak detector and estimator are held fixed; only the preprocessing action changes. The design makes both successes and failures of sequential adaptation auditable.

Fig 1 illustrates this controlled comparison.

**Fig 1.**
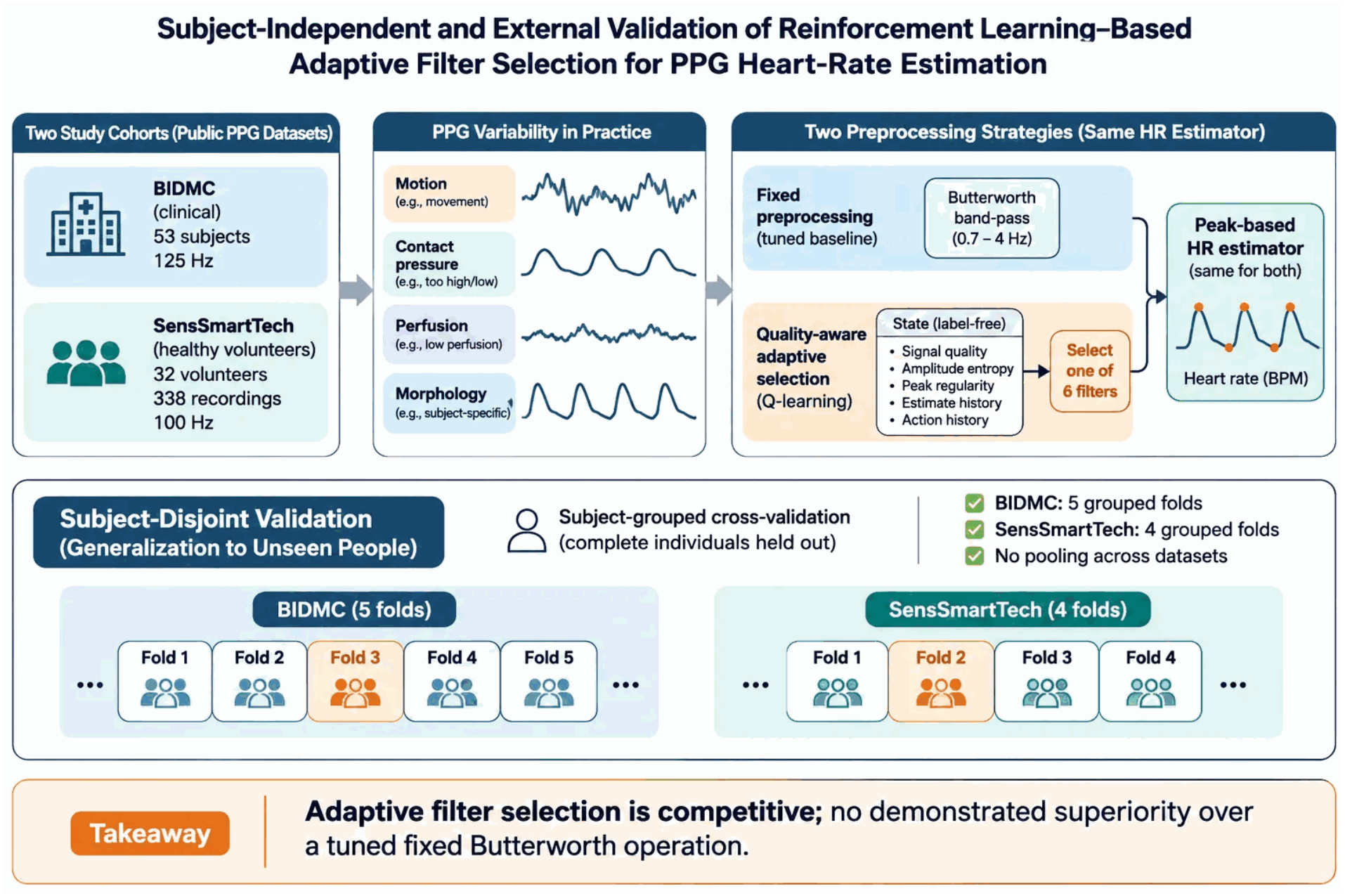
Study motivation and subject-independent evaluation.

Random window splits are unsuitable for this question because neighbouring windows share subject identity and recording conditions. We instead use subject-grouped folds, fit every learned quantity inside each training fold, and report performance at the subject level. The resulting analysis tests generalization to unseen people rather than repetition within known recordings.

The study contributes a reproducible six-action benchmark, a tabular sequential-control formulation using label-free state variables, and an external subject-grouped replication on a second public PPG dataset. The evidence does not support a universal advantage for Q-learning: a fixed 0.7–4 Hz Butterworth operation is competitive in BIDMC and performs best in the external replication. That outcome is informative because it establishes a strong fixed baseline that future adaptive methods must exceed under the same protocol.

## 2 Related work

### 2.1 PPG heart-rate estimation

Recent roadmaps identify motion, contact pressure, perfusion, sensor placement, and processing choices as major determinants of PPG-derived measurements [1, 2]. Interpretable heart-rate estimators usually apply detrending or band-pass filtering before peak detection, whereas adaptive filters, sensor fusion, and motion-aware pipelines seek robustness when the noise distribution changes [3–6]. The present study keeps the peak estimator fixed and asks the narrower causal engineering question: does selecting among explicit preprocessing operators improve held-out-subject performance?

Signal-quality assessment is central because one operator may suppress noise in one window while attenuating useful morphology in another. Recent systems use residual variation, reconstructed dynamics, learned quality labels, and anatomical-site factors [7–10]. We therefore combine a residual-based quality index, amplitude entropy, and peak regularity; all are label-free at deployment.

### 2.2 Sequential decision methods for signal processing

Monte-Carlo learning estimates action values from complete returns, Q-learning bootstraps from the greedy continuation value, and SARSA uses the continuation action selected by its behaviour policy [11]. A contextual bandit removes temporal credit assignment while retaining state-conditioned choice. These distinctions are relevant because each filter changes the previous estimate and switching context. Quality-aware PPG processing has demonstrated the value of condition-dependent processing [12, 13], but adjacent windows from one recording must not be split across training and testing. Accordingly, our comparison combines grouped cross-validation, fixed-filter and supervised baselines, and subject-level inference. A transparent tabular policy is an appropriate first test for 53 subjects; higher-capacity policies should be considered only under the same leakage controls.

## 3 Materials and methods

### 3.1 Integrated mathematical description

The equations below are introduced at the point where each operation is used. They define the reproducible computation, not a claim of theoretical superiority. A sampled PPG record *x*[*n*] = *p*(*n/f*_*s*_) is transformed by the selected explicit filter action,

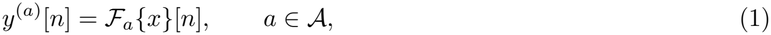

and each centred *L*-sample window produces the median inter-beat estimate

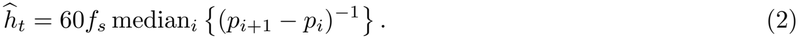

The label-free state is 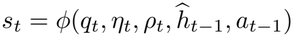 and the reward is 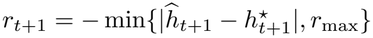. Q-learning consequently updates only this finite action table:

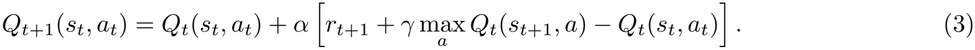

Subject grouping guarantees 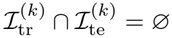 in every fold. Held-out subject accuracy is reported as 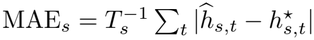 and agreement is reported with Bland–Altman bias 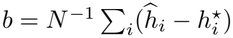. Thus, preprocessing, learning, and evaluation remain traceable in the same narrative flow.

### 3.2 Dataset and signal preparation

The study used the BIDMC PPG and Respiration Dataset v1.0.0, comprising 53 eight-minute recordings acquired from critically ill patients during hospital care [14]. PPG waveforms are sampled at 125 Hz and monitor numerics at 1 Hz. We analysed the PLETH waveform and PULSE numeric channel without excluding difficult recordings. The public files are available from PhysioNet under the Open Data Commons Attribution License (BIDMC PPG and Respiration Dataset v1.0.0, https://doi.org/10.13026/C2208R; accessed 21 August 2026).

Missing PPG samples were linearly interpolated and boundary gaps were forward/backward filled. With *F*_*s*_ = 125 Hz, the window length was *W* = 8*F*_*s*_ = 1000 samples and the stride *S* = 4*F*_*s*_ = 500 samples, yielding 119 windows per recording and 6307 windows overall. For subject *p* and window *j*,

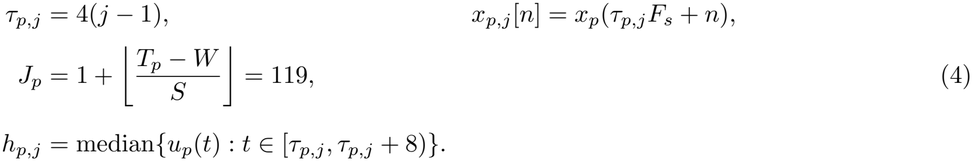

where 0 *≤ n < W* and *u*_*p*_(*t*) is the PULSE channel. If a window contained no finite numeric sample, the value interpolated at its midpoint was used; references were restricted to 35–220 beats per minute (BPM). The chronologically ordered windows of each subject constitute one 119-step episode. Adjacent windows share 4 s, so subjects rather than windows are treated as independent units in statistical inference.

### 3.3 Filter actions and heart-rate estimator

At each window the agent selected one action from the six-element set in Table 1. Filter parameters are part of the action, so selecting a Butterworth filter also selects its lower and upper cutoff frequencies and order. The raw action leaves the signal unchanged. Moving-average and Savitzky–Golay filters use centred finite-window operations. Butterworth filters are implemented as zero-phase second-order-section filtering to avoid phase displacement before peak detection.

**Table 1.**
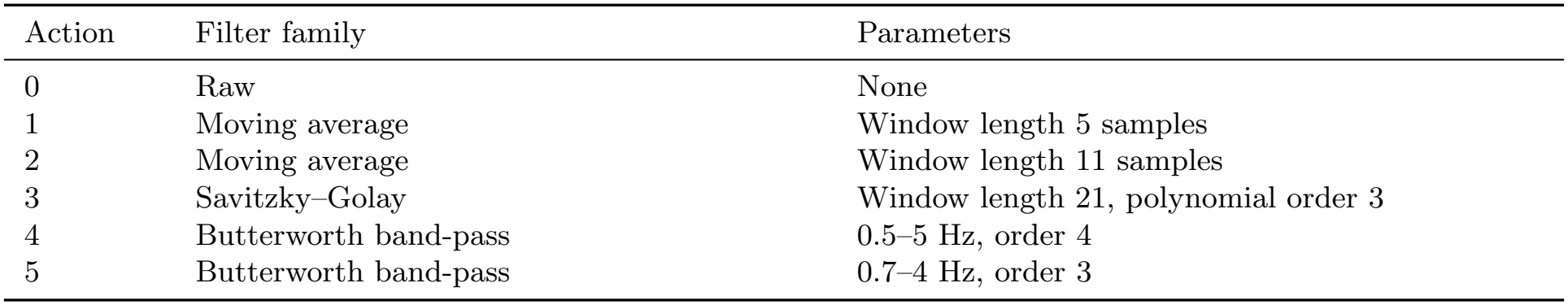
Filter actions used by every adaptive method.

| Action | Filter family | Parameters |
|---|---|---|
| 0 | Raw | None |
| 1 | Moving average | Window length 5 samples |
| 2 | Moving average | Window length 11 samples |
| 3 | Savitzky–Golay | Window length 21, polynomial order 3 |
| 4 | Butterworth band-pass | 0.5–5 Hz, order 4 |
| 5 | Butterworth band-pass | 0.7–4 Hz, order 3 |

Formally, the action-conditioned signal is *y*_*t,a*_ = *F*_*a*_(*x*_*t*_), where

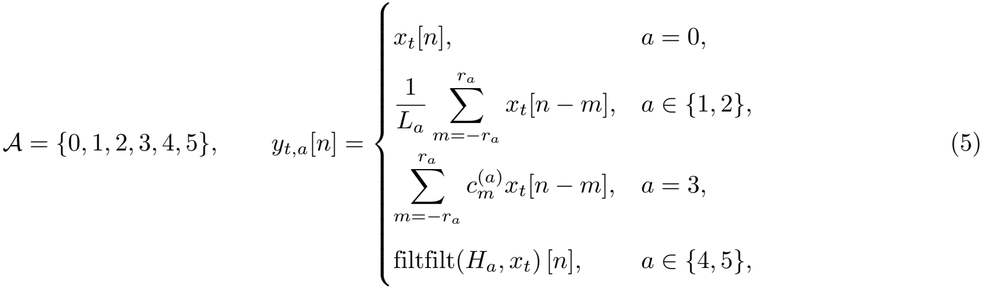

where *L*_*a*_ = 2*r*_*a*_ + 1 is the moving-average length,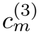 are the Savitzky–Golay least-squares coefficients, and *H*_*a*_ is the specified Butterworth second-order-section cascade. The two Butterworth actions are therefore different operators, not merely two labels for the same filter family.

The filtered signal was standardized as *z*_*t,a*_[*n*] = (*y*_*t,a*_[*n*] *− µ*_*t,a*_)*/*(*σ*_*t,a*_ + 10^*−*8^). Peaks were detected with a minimum separation of 0.5 s and a prominence threshold of 0.35 standardized units. If *P*_*t,a*_ = *{p*_1_, …, *p*_*K*_*}* denotes the detected peaks, then, for *K ≥* 2, the median inter-peak interval was converted to BPM,

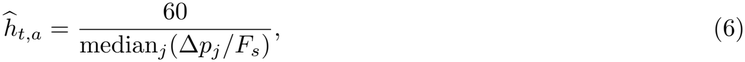

where Δ*p*_*j*_ is an inter-peak distance in samples. Estimates outside 35–220 BPM or windows with fewer than two valid peaks were marked as failed. The training loss was capped at 50 BPM for numerical stability, while failures remained explicitly counted in the reported failure rate.

### 3.4 State representation

The state at time *t* is

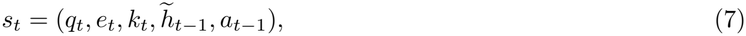

where *q*_*t*_ is the signal-quality index, *e*_*t*_ is normalized histogram entropy, *k*_*t*_ is peak quality, 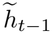 is the previous estimate, and *a*_*t−*1_ is the previous action. The first three current-window features are computed without reference labels. The previous heart rate is initialized by the median training reference rate at the beginning of an episode and thereafter is the previous predicted value. The previous action is initialized to a null symbol.

For each fold, the four continuous variables are quantized into three bins using the 33rd and 66th percentiles of the training subjects only. The previous-action coordinate has seven levels: a null symbol and the six filter actions. For training-only cut points *c*_*v*,1_ and *c*_*v*,2_,

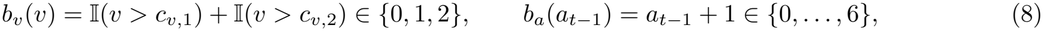

where the null action is encoded as *−*1. Row-major mapping of the five coordinates gives 3^4^ *×* 7 = 567 states. All bin edges and initialization values are estimated independently within each training fold.

Let 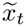 be the 31-sample, third-order Savitzky–Golay smooth, *δ* = 10^*−*8^, *p*_*t,b*_ the probability in histogram bin *b, R*_*i*_ an inter-beat interval, and *π*_*i*_ a normalized peak prominence. The label-free signal-quality index is

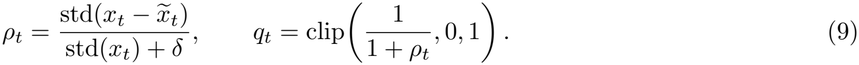

For the 32-bin histogram, *n*_*t,b*_ is the count in bin *b* and 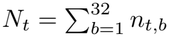. With *p*_*t,b*_ = *n*_*t,b*_*/*(*N*_*t*_ + *δ*), normalized entropy is

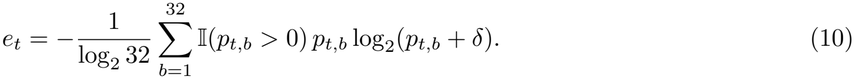

If *P*_*t*_ = *{p*_1_, …, *p*_*K*_*}* are the quality-assessment peaks, *R*_*i*_ = (*p*_*i*+1_ *− p*_*i*_)*/F*_*s*_ are the inter-beat intervals, and *π*_*i*_ are their normalized prominences, then

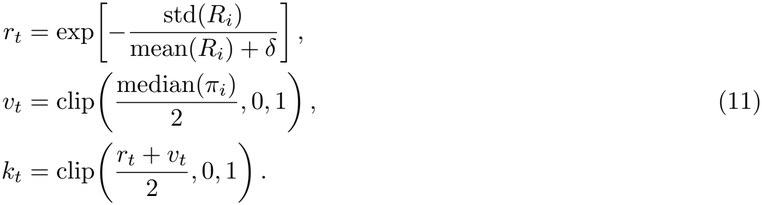

when *K ≥* 2; otherwise *k*_*t*_ = 0. Equations 9–11 make the state variables reproducible without using the held-out reference heart rate.

### 3.5 Framework overview

Fig 2 summarizes the complete implementation. Consecutive BIDMC windows are retained as subject-level episodes, while the state encoder exposes only information available at decision time. The controller selects one interpretable filter–parameter action, and the reference heart rate enters the learning reward only for training subjects; the held-out policy selects actions without the reference, and the reference is used only afterward to score predictions.

**Fig 2.**
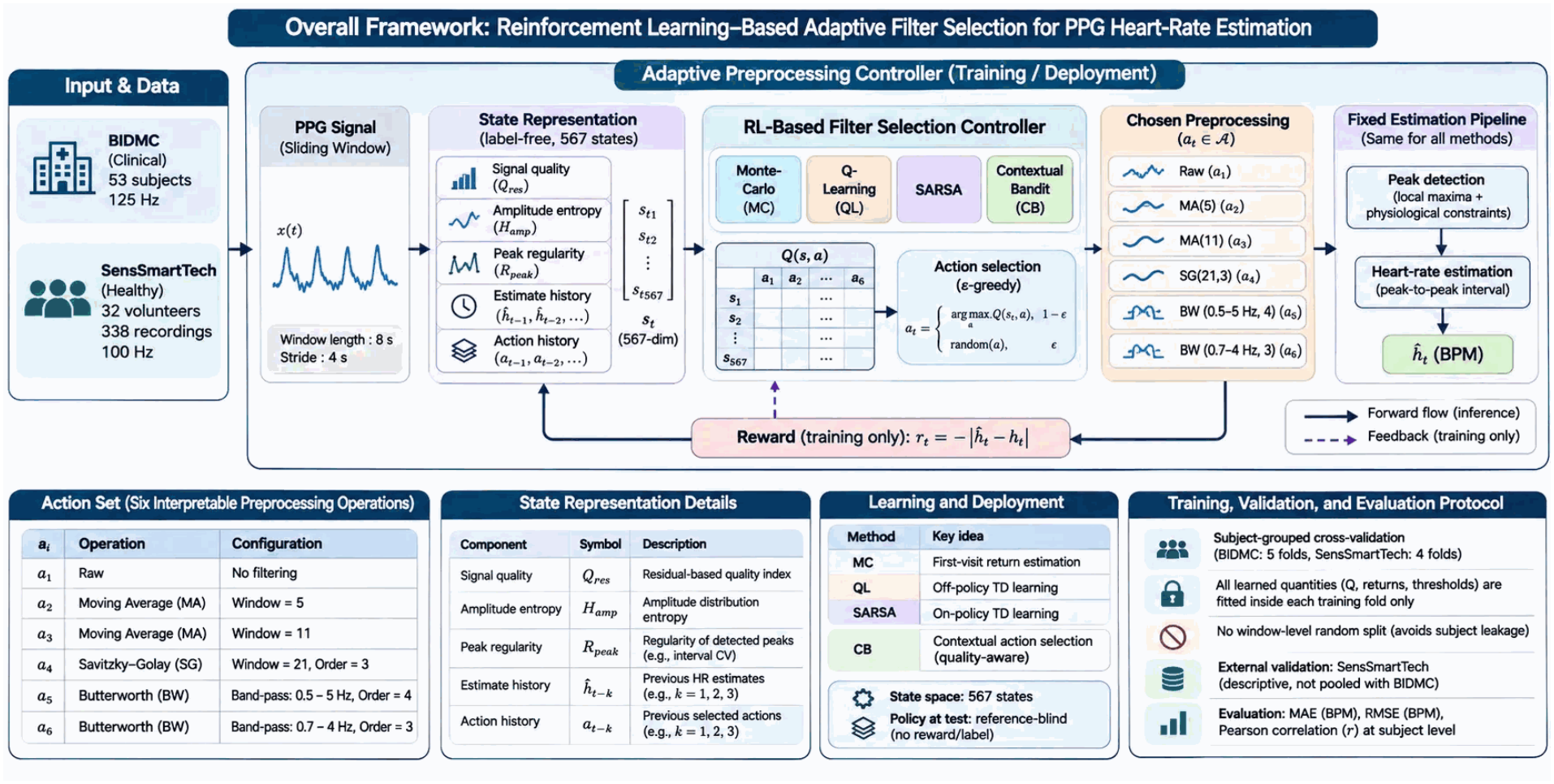
Adaptive preprocessing architecture and evaluation protocol.

### 3.6 Sequential RL formulation

For an action *a*_*t*_, the immediate reward is the clipped negative absolute error with a switching penalty:

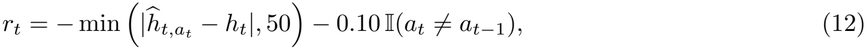

where *h*_*t*_ is the window reference. The reward is evaluated only for training subjects; held-out rollout uses the learned table and observed state but never the held-out reference.

Every-visit Monte-Carlo learning accumulates discounted returns along each complete subject episode. For an episode of length *T*, the return from time *t* is

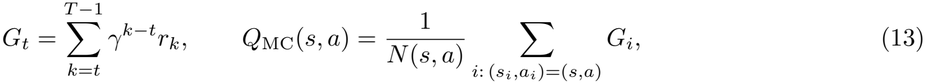

where *N* (*s, a*) is the every-visit count. Algorithm 1 summarizes the common training and held-out evaluation procedure.

Q-learning uses the off-policy update

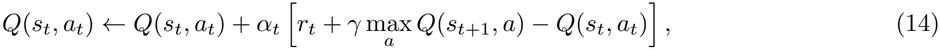

where the terminal target omits the continuation term.

SARSA replaces the maximum with the value of the next action sampled from the same epsilon-greedy behaviour policy,

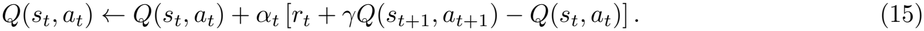

This on-policy target uses the action sampled from the same behaviour policy.

The contextual bandit uses the same state and action set but averages immediate rewards without a temporal bootstrap:

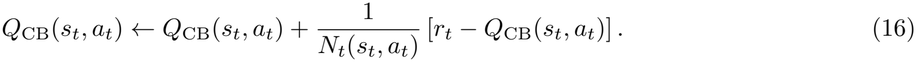

For Q-learning and SARSA, 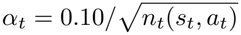 after the visit count is incremented and *γ* = 0.95. The common exploration policy is

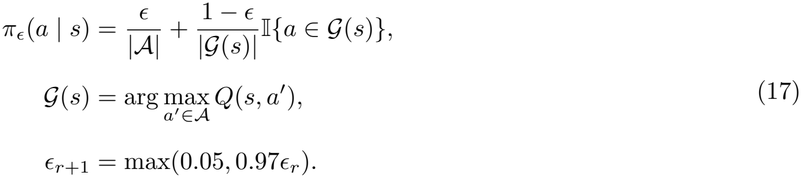

#### Algorithm 1

Unified adaptive-filter training and evaluation

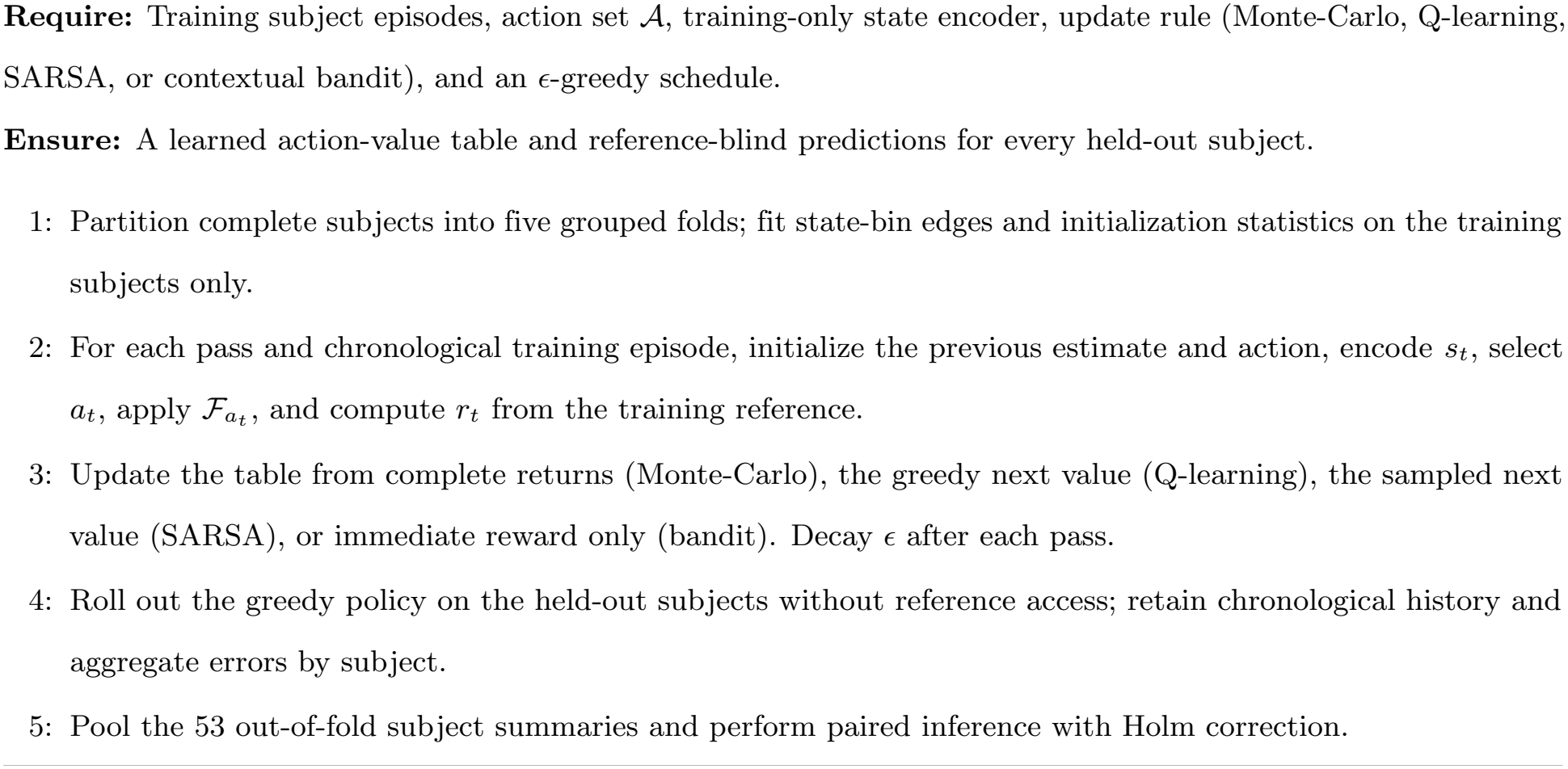

All adaptive methods use epsilon-greedy action selection with uniform random exploration. The primary analysis uses three seeds (11, 22, and 33), 40 passes over the training episodes, an initial *ϵ* = 1.0, a minimum of 0.05, and multiplicative decay 0.97 after each pass. Ties among greedy actions are randomized. Fixed-filter baselines always select one action from Table 1. The supervised baseline is a random-forest classifier trained on the state context [7, 15, 16], with the training label equal to the action having the smallest observed training-window absolute error. This classifier is a strong, label-informed baseline, but it is not given held-out references.

The three temporal-learning algorithms share the same state encoder, reward, action set, episode order, and exploration schedule. Their executable procedures are placed immediately after their respective update equations so that each algorithm remains aligned with the surrounding explanation.

### 3.7 Subject-independent evaluation

Five-fold GroupKFold partitioning was performed using subject identity as the grouping variable. In each fold, approximately 42–43 subjects were used for training and 10–11 subjects were held out for testing. Every subject occurred in exactly one test fold; no overlapping windows from one subject crossed the train–test boundary. State bin edges, the initial reference rate, action-value tables, and the supervised classifier were fitted using the training subjects in each fold only.

Let *P* = *{*1, …, 53*}* denote the subjects and let (*T*_*f*_, *V*_*f*_) be the training and test subject sets for fold *f*. The grouped design satisfies

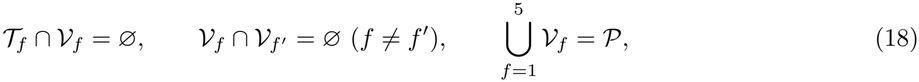

and all learned quantities in fold *f* are functions of *T*_*f*_ only. This is the formal separation that prevents the correlated windows of one subject from appearing on both sides of a split.

The primary inference unit is the subject. For every method and subject, predictions from that subject’s held-out windows were aggregated into subject-level MAE, RMSE, and Pearson correlation. The reported means and standard deviations therefore describe the 53 subject-level observations, not the much larger number of correlated windows. Bootstrap confidence intervals used 2000 resamples of subjects. Q-learning was the prespecified reference policy for paired comparisons. Two-sided paired *t* tests and Wilcoxon signed-rank tests compared Q-learning with every other method, and Holm correction was applied to the Wilcoxon family at *α* = 0.05. Fold-level tests are reported only as exploratory because there are five folds.

### 3.8 Evaluation metrics and agreement analysis

For *N* finite predictions, the principal error metrics are

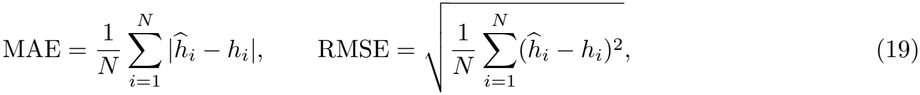

and Pearson correlation is calculated between predicted and reference rates as a complementary association measure. For Bland–Altman analysis, 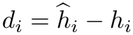 and 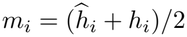; the bias and 95% limits of agreement are

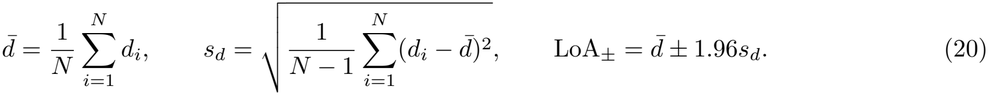

Agreement summaries are descriptive because each subject contributes multiple overlapping windows. Metrics are first computed within each held-out subject and then averaged with equal subject weight, 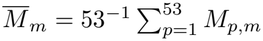. Paired differences *D*_*p,m*_ = MAE_*p,m*_ *−* MAE_*p,Q*_ preserve the subject as the independent unit.

## 4 Results

### 4.1 Protocol audit

The completed run retained all 53 BIDMC subjects and generated 6307 consecutive windows. Every subject contributed 119 windows, spanning 0–479.99 s. The grouped split therefore held out complete subjects rather than randomly distributing highly overlapping windows. All six action specifications were evaluated in every fold, and the adaptive policies were trained on the same training subjects and tested on the same held-out subjects. The exported configuration, subject audit, window-level predictions, fold summaries, ablation data, and epsilon-sensitivity data are included with the analysis package.

### 4.2 Primary subject-level comparison

Table 3 reports subject-level means and standard deviations across all 53 subjects. Q-learning achieved MAE 3.840 *±* 8.965 BPM, RMSE 5.198 *±* 9.329 BPM, and correlation 0.274. The best fixed configuration by mean MAE was the third-order 0.7–4 Hz Butterworth filter, with MAE 3.819 *±* 8.956 BPM and RMSE 5.021 *±* 9.335 BPM. The difference in mean MAE between this fixed filter and Q-learning was 0.021 BPM, which is negligible relative to the between-subject standard deviation. The fixed 0.5–5 Hz fourth-order Butterworth filter was also competitive.

**Table 2.** Dataset, episode, and evaluation configuration.

| Item | Setting |
|---|---|
| Dataset | BIDMC PPG and Respiration Dataset v1.0.0 |
| Subjects and duration | 53 recordings; 8 min each |
| Sampling frequency | 125 Hz PPG; 1 Hz numerics |
| Window and stride | 8 s and 4 s |
| Windows | 119 per subject; 6307 total |
| Episode definition | Chronologically ordered windows within subject |
| Cross-validation | Five-fold subject-grouped cross-validation |
| Primary inference unit | Subject; *N* = 53 |
| Agent seeds | 11, 22, 33 |
| Primary training passes | 40 episode passes |
| Primary exploration | *ϵ*<sub>0</sub> = 1.0, *ϵ*<sub>min</sub> = 0.05, decay 0.97 |
| Bootstrap | 2000 subject resamples |

**Table 3.** Primary subject-level performance across the 53 held-out subjects.

| Method | MAE (BPM) | RMSE (BPM) | Correlation |
|---|---|---|---|
| Fixed: Butterworth 0.7–4 Hz, order 3 | 3.819 ± 8.956 | 5.021 ± 9.335 | 0.273 |
| Fixed: Butterworth 0.5–5 Hz, order 4 | 3.838 ± 8.963 | 5.168 ± 9.341 | 0.269 |
| Q-learning | 3.840 ± 8.965 | 5.198 ± 9.329 | 0.274 |
| Fixed: Savitzky–Golay | 3.854 ± 8.916 | 5.341 ± 9.307 | 0.267 |
| SARSA | 3.861 ± 8.969 | 5.272 ± 9.346 | 0.273 |
| Contextual bandit | 3.863 ± 8.993 | 5.248 ± 9.357 | 0.272 |
| Supervised action classifier | 3.863 ± 9.027 | 5.230 ± 9.379 | 0.281 |
| Fixed: raw | 3.878 ± 9.050 | 5.291 ± 9.376 | 0.276 |
| Monte-Carlo | 3.874 ± 8.971 | 5.292 ± 9.364 | 0.275 |
| Fixed: moving average 11 | 3.885 ± 8.925 | 5.401 ± 9.345 | 0.269 |
| Fixed: moving average 5 | 3.892 ± 9.027 | 5.303 ± 9.405 | 0.275 |

The adaptive methods did not form a uniformly ordered family. Q-learning had the lowest MAE among the learning policies, while the supervised action classifier had the highest mean correlation (0.281). Monte-Carlo and SARSA were close to the contextual bandit and Q-learning, indicating that the current state/action representation produces only modest separation among temporal credit-assignment strategies. The raw and smoothing baselines were similarly close, which shows that the task is not solved by a large global advantage for one preprocessing family.

Bootstrap 95% confidence intervals were [1.856, 6.490] BPM for the best fixed filter’s MAE and [1.856, 6.465] BPM for Q-learning. Window-level failure rates were below 0.1% for every adaptive method. Fig 3 shows the between-subject spread for all 11 methods, while Fig 4 displays bootstrap intervals for all three principal metrics.

**Fig 3.**
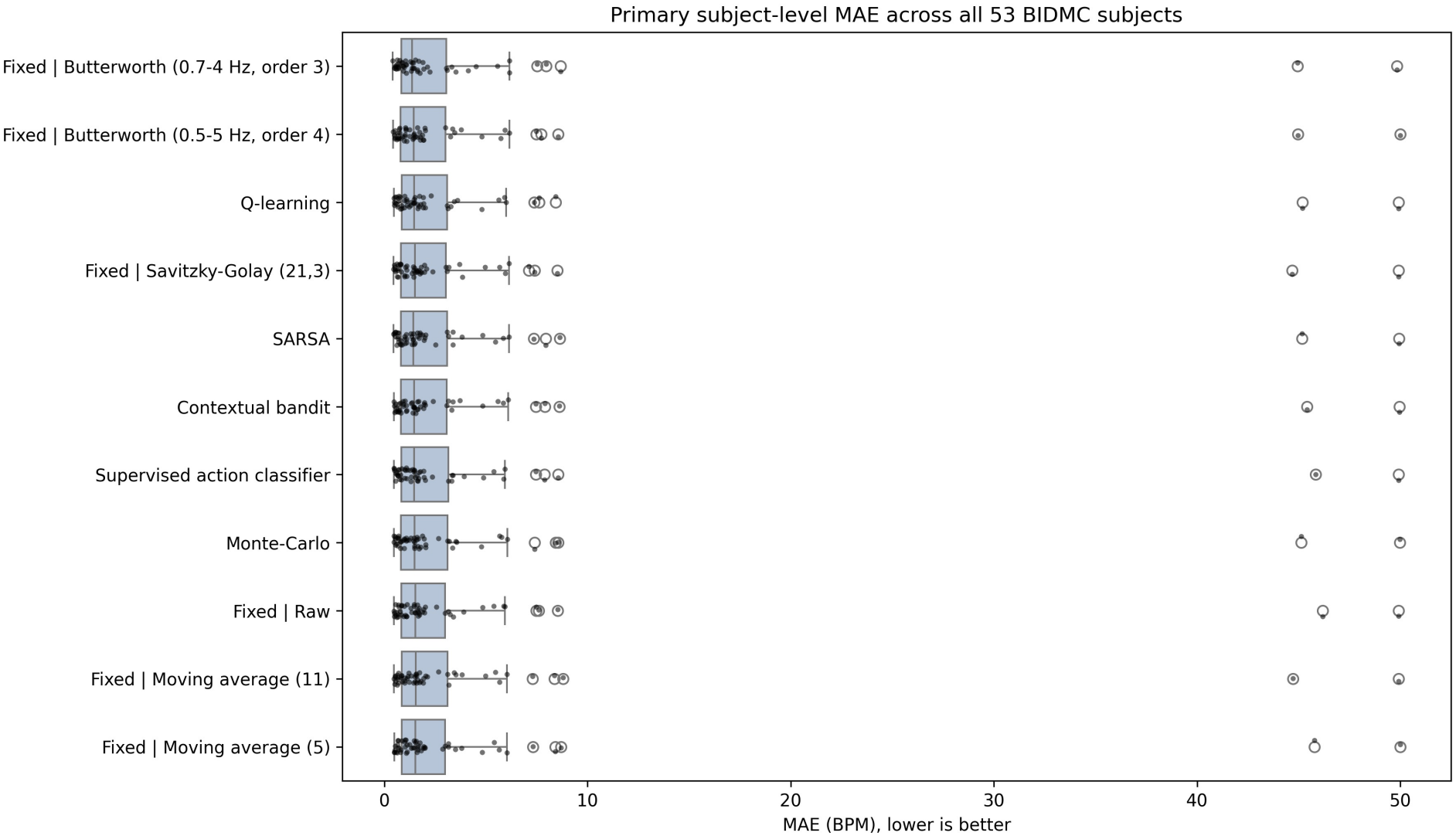
Held-out subject-level MAE for all 11 methods. Each method is summarized across the same 53 BIDMC subjects. Boxes and plotted subject values show between-subject spread; the horizontal axis reports MAE in BPM, with lower values better.

**Fig 4.**
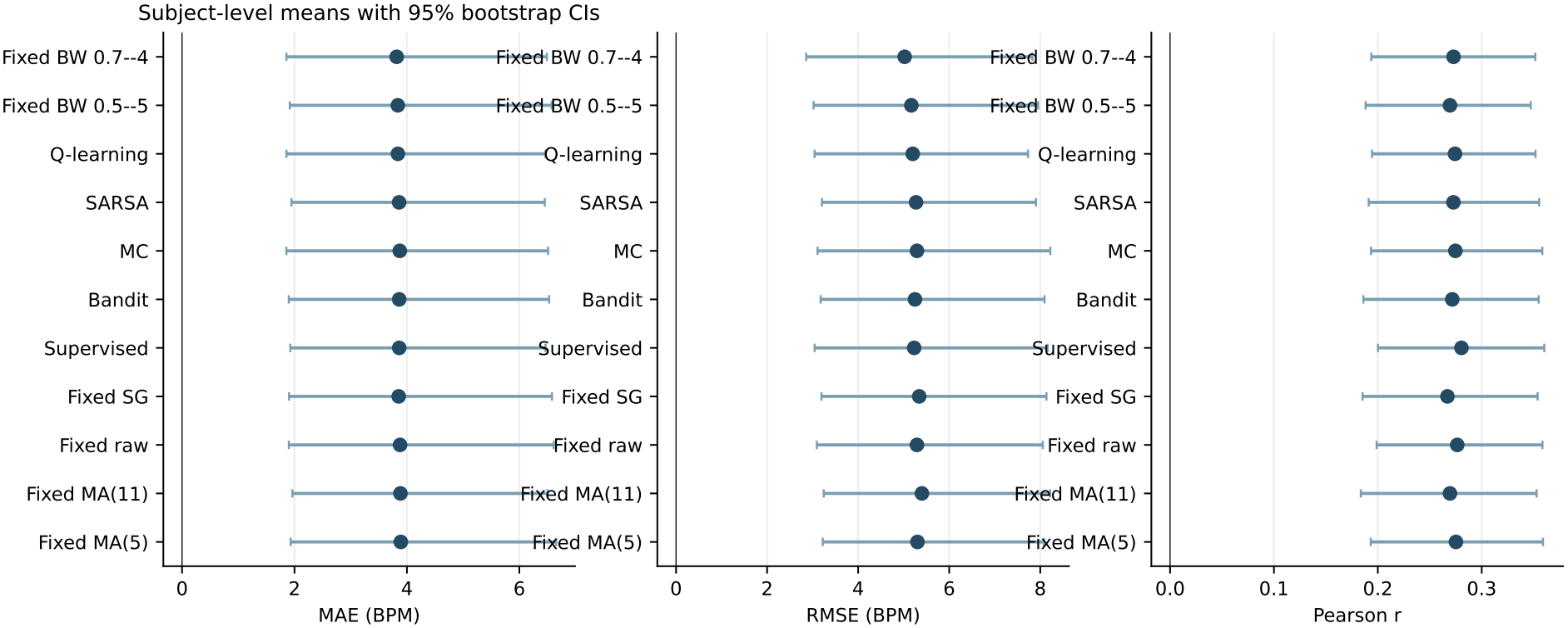
Subject-level metrics with bootstrap 95% confidence intervals. Panels report mean MAE (BPM), RMSE (BPM), and Pearson correlation for the same 11 methods and 53 held-out BIDMC subjects. Correlation is dimensionless.

### 4.3 Agreement and significance

The subject-level Bland–Altman bias for Q-learning was *−*2.347 BPM, with the mean subject-level lower and upper limits of agreement at *−*9.336 and 4.641 BPM, respectively. The corresponding bias for the best fixed

Butterworth filter was *−*2.413 BPM, with limits *−*9.356 and 4.530 BPM. These summaries indicate a small negative bias and broad subject-to-subject variability. The negative bias is not evidence that the adaptive policy is clinically interchangeable with a reference monitor; it describes the direction of error in this dataset. Fig 5B shows the agreement plots alongside the five-fold method comparison; its ablation and exploration panels use the separate exploratory 25-pass setting.

**Fig 5.**
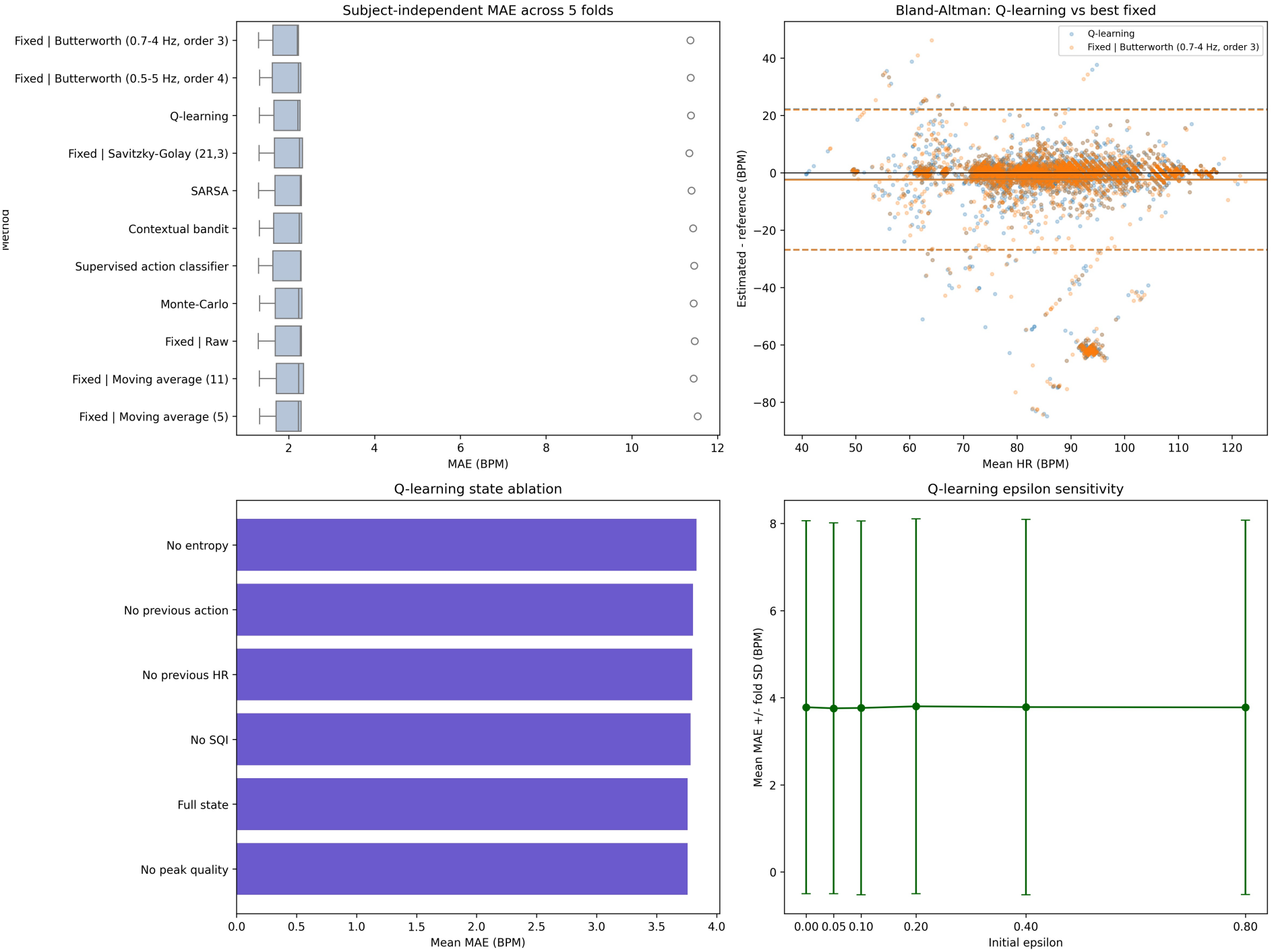
Four-panel summary of the BIDMC benchmark. (A) Method MAE across five subject-disjoint folds. (B) Bland–Altman agreement for Q-learning and the best fixed Butterworth filter. (C) Q-learning state ablation. (D) Initial-exploration sensitivity. Panels C and D use the exploratory 25-pass setting and should not be read as the primary 40-pass subject-level comparison in Table 3.

Table 4 summarizes the primary paired tests. The unadjusted Wilcoxon comparison between Q-learning and the contextual bandit was *p* = 0.0587, and the comparison with the best fixed Butterworth filter was *p* = 0.0804. After Holm correction across the ten prespecified comparisons, the adjusted values were at least 0.5875. Consequently, the study does not demonstrate a statistically significant advantage of Q-learning over any comparator. This conclusion is consistent with the small numerical differences in Table 3.

**Table 4.** Primary significance and Bland–Altman results for the main adaptive policies and the best fixed filter.

| Comparison or method | Wilcoxon *p* | Holm *p* | Bias (BPM) |
|---|---|---|---|
| Q-learning vs contextual bandit | 0.0587 | 0.5875 | – |
| Q-learning vs fixed Butterworth 0.7–4 Hz | 0.0804 | 0.6701 | – |
| Q-learning vs SARSA | 0.1062 | 0.6701 | – |
| Q-learning vs Monte-Carlo | 0.0900 | 0.6701 | – |
| Q-learning | – | – | −2.347 |
| Fixed Butterworth 0.7–4 Hz | – | – | −2.413 |

### 4.4 State ablation

The state ablation used Q-learning with 25 passes per fold and is exploratory rather than a replacement for the primary 40-pass subject-level comparison. Removing entropy, previous action, or previous heart rate increased mean MAE from 3.758 BPM to 3.833, 3.803, and 3.795 BPM, respectively. Removing peak quality changed MAE by only *−*0.001 BPM. Fig 5C shows the exploratory ablation comparison. The pattern supports further evaluation of entropy and history but does not establish that every component is necessary.

### 4.5 Exploration sensitivity

Initial *ϵ* values of 0, 0.05, 0.10, 0.20, 0.40, and 0.80 were tested with 25 passes per fold. Their equal-fold mean MAEs are reported in Table 5. The lowest observed value occurred at *ϵ*_0_ = 0.05, but the fold standard deviations were 4.26–4.31 BPM and no multiple-seed inference was planned; the ranking is therefore descriptive. Fig 5D visualizes the fold-level variation in this sensitivity check.

**Table 5.** Exploratory state-ablation and initial-exploration sensitivity across five held-out folds. Values are mean *±* fold-level standard deviation where available.

| Configuration | MAE (BPM) | RMSE (BPM) | Correlation |
|---|---|---|---|
| *Panel A: state ablation* |  |  |  |
| Full state | 3.758 ± 4.289 | 7.654 ± 7.984 | 0.767 |
| No SQI | 3.783 ± 4.320 | 7.690 ± 7.967 | 0.768 |
| No entropy | 3.833 ± 4.340 | 7.790 ± 7.960 | 0.761 |
| No peak quality | 3.757 ± 4.291 | 7.579 ± 7.977 | 0.769 |
| No previous HR | 3.795 ± 4.281 | 7.710 ± 7.915 | 0.766 |
| No previous action | 3.803 ± 4.307 | 7.800 ± 7.912 | 0.763 |
| *Panel B: initial exploration ϵ*<sub>0</sub> |  |  |  |
| *ϵ*<sub>0</sub> = 0.00 | 3.782 ± 4.283 | 7.747 | 0.764 |
| *ϵ*<sub>0</sub> = 0.05 | 3.757 ± 4.259 | 7.650 | 0.764 |
| *ϵ*<sub>0</sub> = 0.10 | 3.765 ± 4.292 | 7.649 | 0.768 |
| *ϵ*<sub>0</sub> = 0.20 | 3.802 ± 4.304 | 7.771 | 0.766 |
| *ϵ*<sub>0</sub> = 0.40 | 3.785 ± 4.308 | 7.693 | 0.765 |
| *ϵ*<sub>0</sub> = 0.80 | 3.778 ± 4.297 | 7.682 | 0.765 |

### 4.6 External validation on an independent public PPG dataset

To assess whether the conclusions from BIDMC depend on a single acquisition setting, we repeated the same six-action filter-selection benchmark on the public SensSmartTech dataset. This external dataset contains 338 separate 30-s PPG recordings from 32 healthy volunteers, sampled at 100 Hz, with ECG-derived median heart-rate references. We used four subject-grouped folds, thereby ensuring that a volunteer did not contribute recordings to both training and test folds. The same peak-based estimator, capped absolute-error reward, filter actions, and Monte-Carlo, Q-learning, and contextual-bandit policies were retained; only sampling-rate-dependent filtering and peak-distance settings were adapted to the acquisition rate.

The datasets were not pooled because their populations, sensors, recording lengths, sampling rates, and protocols differ. Table 6 is therefore a descriptive external comparison of mean held-out subject-fold error, rather than a cross-dataset hypothesis test. The narrow Butterworth filter remained the strongest fixed baseline in both datasets. On SensSmartTech, the 0.7–4 Hz Butterworth action achieved 3.221 BPM MAE, compared with 3.551 BPM for both the contextual bandit and Monte-Carlo policies and 3.744 BPM for Q-learning. The corresponding BIDMC MAEs were 3.743, 3.787, 3.797, and 3.764 BPM, respectively. Thus, the external result reproduces the principal conclusion: the tabular adaptive policies are competitive, but they do not surpass a well-chosen fixed band-pass filter.

**Table 6.** Descriptive cross-dataset comparison using held-out subject folds. Lower values are better. The datasets are not pooled.

| Method | BIDMC MAE (BPM) | SensSmartTech MAE (BPM) |
|---|---|---|
| Fixed Butterworth (0.7–4 Hz) | 3.743 | 3.221 |
| Contextual bandit | 3.787 | 3.551 |
| Monte-Carlo | 3.797 | 3.551 |
| Q-learning | 3.764 | 3.744 |
| Fixed Butterworth (0.5–5 Hz) | 3.763 | 3.930 |

The external analysis also showed that recordings made after activity were more difficult: the best fixed filter had MAE 3.947 BPM after activity versus 1.393 BPM before activity, while Q-learning had 4.764 versus 1.404 BPM. Q-learning selected the 0.7–4 Hz Butterworth filter most often in both conditions (51.24% after activity and 55.21% before activity), indicating that the learned policy largely recovers the fixed-filter baseline. The four-fold Q-learning–best-fixed MAE difference was +0.523 BPM; paired *t*-test and Wilcoxon *p*-values were 0.121 and 0.250, respectively. These *p*-values are exploratory because only four grouped folds are available. Bland–Altman, subject-level, and activity-stratified analyses are therefore reported as complementary descriptions of generalization and error heterogeneity, not as evidence of clinical superiority.

## 5 Discussion

### 5.1 What the comparison establishes

The principal result is a boundary condition for adaptive preprocessing rather than evidence of a universal reinforcement-learning benefit. Under subject-grouped evaluation, Q-learning and the best fixed Butterworth action have nearly identical mean error in BIDMC, and the paired comparisons provide no multiplicity-adjusted evidence that Q-learning is better. The external replication is directionally consistent: the 0.7–4 Hz Butterworth operation is the strongest SensSmartTech comparator, whereas Q-learning does not improve on it. This result matters because a fixed filter is often omitted or weakly tuned when adaptive methods are assessed.

The analysis also separates two questions that are frequently conflated. A controller can choose different actions across windows, yet this flexibility does not by itself imply a lower held-out-subject error. In the present protocol, the state captures quality, entropy, peak regularity, and short-term history; it may not contain enough information to distinguish every physiological or motion-related regime. The closely clustered Monte-Carlo, SARSA, Q-learning, and contextual-bandit results are therefore more consistent with limited action-value separation than with a clear advantage for a particular temporal-credit-assignment rule. before a more complex policy can be interpreted as clinically or practically advantageous.

### 5.2 Reproducibility implications

The value of the present work is therefore methodological as well as empirical. Every action has stated parameters, every fold is subject-disjoint, and all reported inference is based on held-out predictions. This makes a negative or near-null adaptive result useful: it defines a reproducible baseline against which subsequent adaptive PPG systems can be tested without leakage-driven optimism.

## 6 Conclusion

This study presented a complete, subject-independent benchmark for reinforcement learning-based adaptive filter selection in PPG-derived heart-rate estimation. All 53 BIDMC subjects were used, and each recording was represented as a chronological 119-window episode. The state included signal-quality index, entropy, peak quality, previous heart rate, and previous action; actions explicitly encoded filter families and parameters. Monte-Carlo, Q-learning, SARSA, contextual bandit, fixed-filter, and supervised baselines were evaluated with MAE, RMSE, correlation, Bland–Altman analysis, paired significance tests, state ablation, and epsilon sensitivity.

Q-learning was competitive but did not significantly improve on the best fixed Butterworth filter. The appropriate conclusion is therefore not that RL has failed, but that the present adaptive formulation has not yet earned a superiority claim. The released notebook and exported tables make the negative and positive findings auditable. Future work should add independent cohorts, causal filtering, repeated seeds, a stronger reference standard, and carefully budgeted continuous or deep policies. Until those tests are completed, the fixed-filter result is an important baseline and adaptive selection should be presented as a promising framework rather than a clinically validated replacement.

## Acknowledgment and/or disclaimers

The author acknowledges the BIDMC dataset contributors and PhysioNet.

## Declaration of generative AI and AI-assisted technologies

During preparation of this manuscript, the author used OpenAI for language editing, LATEX formatting, and submission-guideline checks. The tool was not used to generate or alter research data, execute the reported statistical analysis, or make scientific decisions. The author reviewed and edited all AI-assisted output and assumes full responsibility for the content of the manuscript.

## Data availability statement

The BIDMC PPG and Respiration Dataset v1.0.0 is publicly available from PhysioNet at https://doi.org/10.13026/C2208R. The analysis notebook and exported result files are supplied as supplementary material.

## Informed consent

Not applicable. This study is a secondary analysis of a de-identified public dataset and involved no new human-participant procedures.

